# PDAC-EcoMap: plastid-associated variation and model sensitivity in survival inference for tumor bacteria in a public pancreatic cancer cohort

**DOI:** 10.64898/2026.12.14.773914

**Authors:** Rushikesh R. Lagad, Naisargi Modha, Aranyak Goswami

## Abstract

Intratumoral bacteria have been proposed as prognostic markers in pancreatic ductal adenocarcinoma (PDAC), but tumor tissue carries little microbial biomass, and several prominent tumor-microbiome findings have not held up under reanalysis. In the public 16S rRNA gene dataset of Riquelme et al. (PRJNA542615), four of 121 filtered amplicon sequence variants (ASVs), assigned to *Saccharopolyspora*, *Collinsella*, *Corynebacterium* and *Staphylococcus*, passed two nomination screens. Chloroplast-assigned reads tracked survival group: all 21 MD Anderson long-term survivors carried them, against 8 of 21 short-term survivors (Fisher’s exact p = 1.6 × 10⁻⁵), and the pattern held within collection eras and at Johns Hopkins (13 of 15 against 2 of 9). With chloroplast fraction entered on a log scale, a form adopted after a linear form had been fitted, and with collection date, no candidate’s centered log-ratio term remained nominally significant in Cox models (*Saccharopolyspora* hazard ratio 0.847, 95% CI 0.704 to 1.020, p = 0.080; others p = 0.29 to 0.38). *Saccharopolyspora* remains unresolved: its estimate depended on how chloroplast content and the taxon were coded, and an exploratory penalized logistic model of survival group kept a nominal association (p = 0.017). In 44 spatial transcriptomics sections from 13 patients, only one candidate-section pair could be tested. We organize this evidence with PDAC-EcoMap, an accounting framework that records which of seven evidence streams could be assessed; in this cohort its scores restate the nomination evidence and summarize coverage rather than add independent support. Independent support for any candidate remains largely unassessed.

**Importance:** Independently validated survival associations of tumor bacteria could inform prognosis and treatment in pancreatic cancer. But a widely cited pan-cancer microbiome biomarker study was retracted in 2024, and low-biomass tumor data are easily shaped by contamination and analysis choices. We show that candidate survival taxa in a widely cited pancreatic cancer cohort are sensitive to adjustment for chloroplast-assigned reads that track survival group, and that one, *Saccharopolyspora*, remains unresolved rather than explained. We also propose a way to record which evidence was assessed, to separate untested from tested-and-failed, and to document deviations from the analysis plan. It is intended to make the evidence behind candidate tumor microbes transparent before they reach mechanistic or clinical work.

## Introduction

Pancreatic cancer accounts for 3.2% of new cancer diagnoses in the United States but 8.4% of cancer deaths, with an estimated 67,530 new cases and 52,740 deaths in 2026, five-year relative survival of 13.7%, and age-adjusted incidence rising by about 0.9% per year over 2014–2023 (1). Worldwide in 2024 it was the eleventh most commonly diagnosed cancer, at an estimated 531,318 new cases, but the sixth leading cause of cancer death, at 490,786 (2).

In 2024, a widely cited pan-cancer study of microbial signatures in blood and tumor tissue was retracted (3, 4), after a reanalysis attributed much of its signal to misclassified human reads and normalization errors (5). The problem is general to low-biomass work. Many tumor specimens carry very little microbial DNA, so reagent and laboratory contaminants can make up a large share of what is sequenced (6–8), and analysis choices such as normalization and compositional transformation can create or remove apparent associations (5, 9, 10). Recent methodological perspectives ask for negative controls, conservative bioinformatics, orthogonal validation and multiple independent lines of evidence before a tumor microbe is reported (11–13).

Pancreatic ductal adenocarcinoma (PDAC) sits at the center of this debate. In mouse models, ablation and transfer experiments support a functional role for the pancreatic tumor microbiome (14), and a pan-cancer study with hundreds of negative controls detected tumor-type-specific intracellular bacteria, including in pancreas (15). We do not question that bacteria can be present in these tumors. The harder question is whether any specific taxon carries prognostic information that survives contamination and confounding. Here the record is mixed. A reanalysis of the deposited human internal transcribed spacer (ITS) data did not reproduce the reported differences in fungal abundance and composition (16), a recent tissue study found low bacterial biomass and no detectable association with chemotherapy outcomes in its cohort (17), and Abe et al. included 15 non-tissue formalin-fixed, paraffin-embedded (FFPE) controls and reported associations between anaerobic genera and prognosis (18), a control design that public datasets rarely make available. A single-cell analysis of two human cohorts reported that a signature of cell-associated bacteria predicted prognosis (19), and a four-year series of 337 negative controls from a murine PDAC study showed that control type, the person processing the samples and processing date all shaped contaminant profiles (20).

A prominent prognostic claim came from Riquelme et al., who reported higher tumor alpha-diversity in long-term survivors and an intratumoral signature (*Pseudoxanthomonas*, *Streptomyces*, *Saccharopolyspora* and *Bacillus clausii*) predictive of long-term survival (21). Their 16S rRNA gene data are public (PRJNA542615), which makes the claim testable by others. Our aim is not to refute their biology, which included fecal transplant experiments we cannot revisit, but to ask what the public sequence data alone can support.

To do this we built PDAC-EcoMap, a framework for deciding whether a candidate microbe deserves follow-up. First, evidence is scored per candidate across seven streams, from contamination robustness to spatial co-localization, and combined into a weighted Microbiome Candidate Priority Score (MCPS; Fig. 1A). Second, a stream that cannot be assessed is recorded as blank, not zero, so missing streams are excluded from the partial score and coverage is reported explicitly (Fig. 1B). In this cohort the streams that can be filled re-test the nomination evidence, so the score summarizes coverage and nomination strength rather than adding independent support. Third, we propose an admission gate: a candidate would be admitted only when enough streams are filled and no known confound is unresolved. The minimum number of streams was not fixed in advance, so the gate is reported here as a proposal, not a prespecified rule. In the spatial stream, which was under version control, rules were written down before the data they govern were examined, and later changes are recorded with their date and reason (Fig. 1C; Supplementary Table 1). The 16S survival analyses were not prespecified in this sense; their deviations, including a post hoc correction to the main adjustment model, are reported where they occur.

**Fig. 1.**
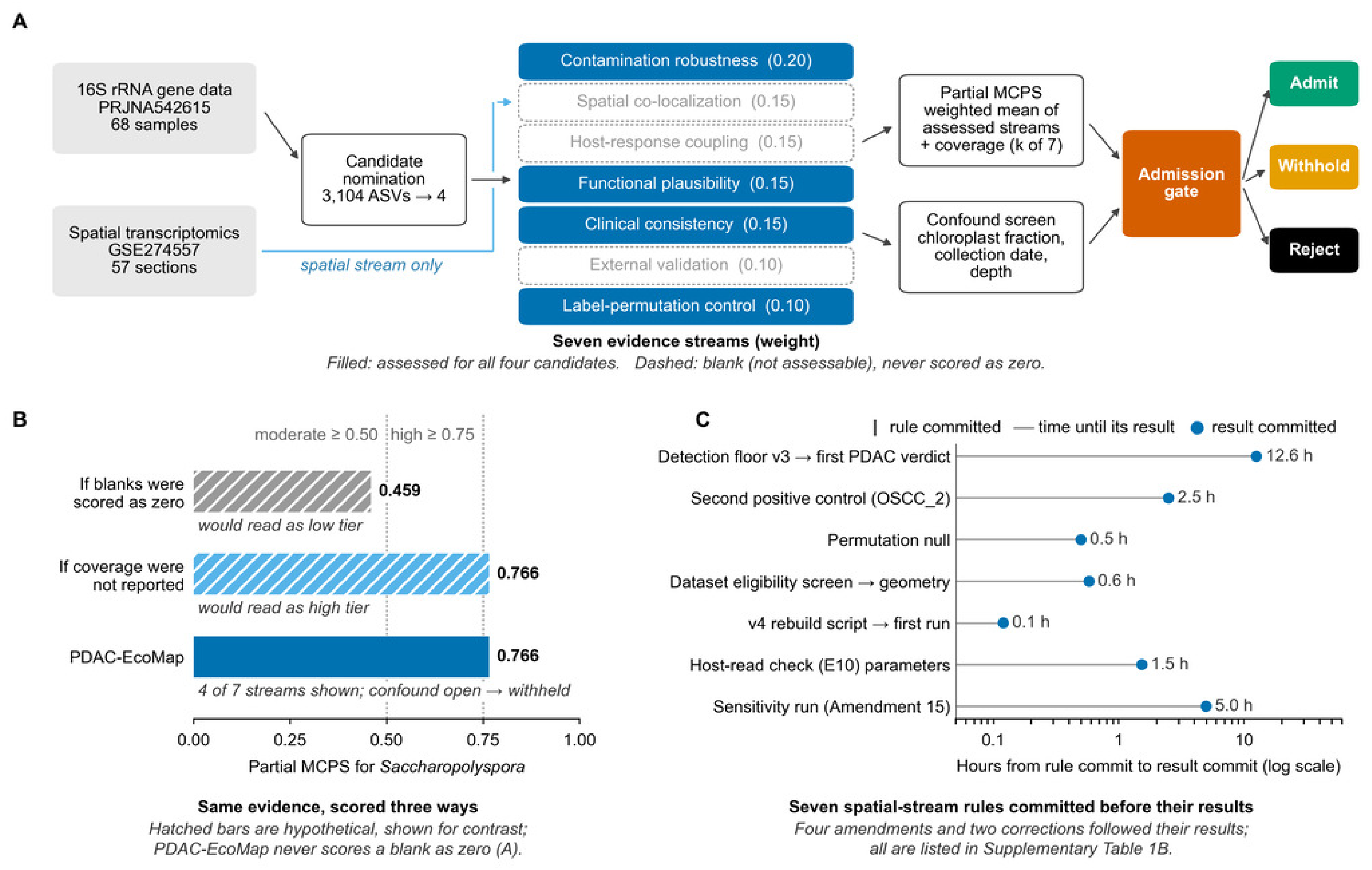
The PDAC-EcoMap evidence framework. (A) Workflow. Candidates nominated from 16S rRNA gene data (PRJNA542615, 68 samples) are scored across seven evidence streams with fixed weights. Filled boxes: streams assessed for all four candidates. Dashed boxes: streams that could not be assessed, recorded as blank and never scored as zero. The partial MCPS is the weighted mean of assessed streams and is always reported with its coverage (k of 7). A separate screen tests technical covariates (chloroplast fraction, collection date, sequencing depth) against outcome. The proposed admission gate combines coverage and confound status into admit, withhold or reject; its coverage threshold was not fixed in advance. Spatial data (GSE274557, 57 sections) feed the spatial co-localization stream. (B) Why blank is not zero. The same evidence for *Saccharopolyspora* scored three ways. Scoring the three unassessed streams as zero gives 0.459, which reads as low priority although no test was failed. Renormalizing over assessed streams without reporting coverage gives 0.766, which reads as high priority although three of seven streams are missing. Hatched bars mark these two hypothetical alternatives, shown for contrast. PDAC-EcoMap keeps the renormalized score but reports coverage (4 of 7) and gates the decision on it and on the unresolved chloroplast confound; the candidate is withheld. Dashed lines mark the tentative moderate (0.50) and high (0.75) tiers. (C) Rules before results. For seven decision rules in the spatial stream, the time from the git commit that fixed the rule to the commit that recorded its result (lead time 0.1 to 12.6 h). Commit hashes are given in the source data; the full record, including the four amendments (8, 11, 16 and 20) and the two corrections (22 and 27 November) made after the result they concern, is Supplementary Table 1B. The E10 parameters (amendment 9) were committed before the E10 run but after the two qualifying sections existed, and amendments 12 and 13 record decisions taken on a result. The 16S analysis notebooks were not under version control; deviations in that stream, including the post hoc change of chloroplast adjustment form, are reported in the text. Source data: Fig1_source_data.xlsx.

Applied to PRJNA542615 and to a separate PDAC spatial transcriptomics cohort that carries no survival data, no candidate meets the bar for admission. We report how each candidate’s association depends on adjustment, why chloroplast-assigned reads that track survival group are the main complication, and which evidence remains missing rather than absent.

## Results

### Four candidate taxa emerge from 3,104 sequence variants

The 68 PRJNA542615 samples yielded 3,104 amplicon sequence variants (ASVs) after denoising. After removing chloroplast, mitochondrial and human-assigned sequences and keeping ASVs present in at least 10% of samples, 121 ASVs remained (Fig. 2A). Sixty-six samples had at least 1,000 reads after the prevalence filter, which was computed over all 68 samples. Survival times exist only for the MD Anderson (MDA) cohort (42 patients, 32 deaths); the Johns Hopkins (JHH) samples carry only a long-term or short-term survivor label.

**Fig. 2.**
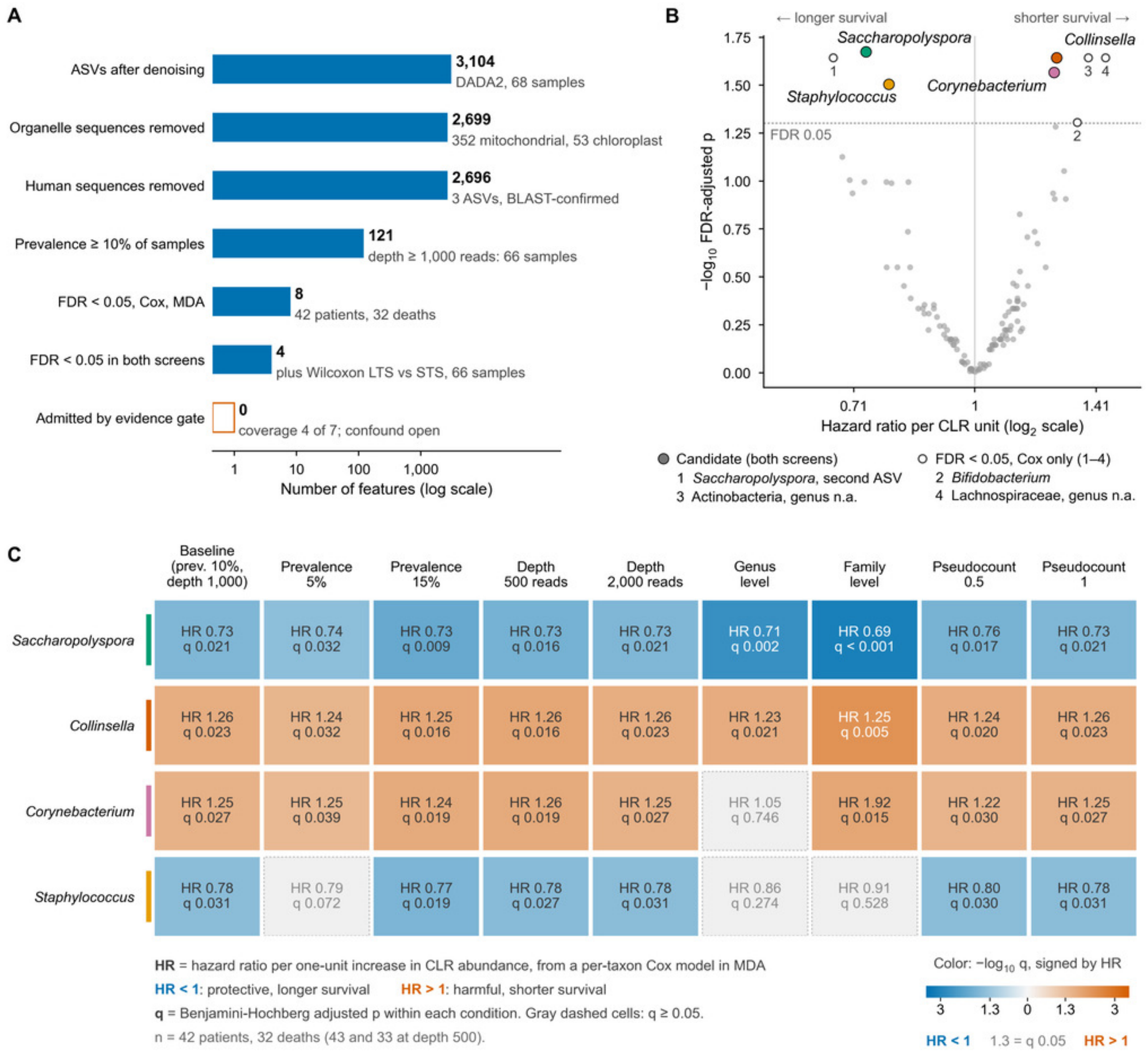
From 3,104 sequence variants to four candidates. (A) Filtering funnel for PRJNA542615. Organelle (352 mitochondrial, 53 chloroplast) were removed by taxonomy, and BLAST-confirmed human sequences (3) by sequence match, before prevalence filtering; ASVs present in at least 10% of samples were retained, and samples with fewer than 1,000 reads were dropped (68 to 66). Per-taxon Cox models in MD Anderson (MDA; 42 patients, 32 deaths) gave 8 ASVs at FDR < 0.05; 4 were also significant in a Wilcoxon comparison of long- and short-term survivors across 66 samples. None was admitted by the evidence gate. The second screen uses overlapping samples and is not an independent replication. (B) Per-taxon Cox models for all 121 ASVs (centered log-ratio abundance, MDA). Filled points: the four candidates, in colors used throughout. Open points: ASVs significant in the Cox screen only (numbered; key in panel). Dashed line: FDR 0.05. (C) Robustness of each candidate across nine preprocessing conditions: prevalence threshold, minimum depth, taxonomic aggregation and CLR pseudocount. Cells give the hazard ratio and Benjamini-Hochberg q within each condition, keyed in the panel. *Saccharopolyspora* and *Collinsella* were significant in all nine conditions; *Corynebacterium* lost significance when aggregated to genus; *Staphylococcus* lost significance at 5% prevalence and at genus and family level. The depth 2,000 and pseudocount 1 conditions reproduce the baseline because no MDA sample lies between 1,000 and 2,000 reads and the default CLR offset equals a pseudocount of 1. Panel C was recomputed from the archived feature table; the baseline reproduces the archived reanalysis estimates to the reported precision. Source data: Fig2_source_data.xlsx.

Per-taxon Cox models in MDA identified eight ASVs significant after Benjamini-Hochberg correction. A per-taxon Wilcoxon comparison of survivor groups across all 66 samples served as the second screen, and four ASVs passed both (Fig. 2B; Table 1). We call these candidates, not cross-validated markers: the second screen is a different test on overlapping samples, and it does not check direction. *Saccharopolyspora* and *Collinsella* stayed significant after false discovery rate (FDR) correction under all nine preprocessing settings we tried (seven distinct, since three reproduce the baseline by construction). *Corynebacterium* lost significance when counted at genus level (Benjamini-Hochberg q = 0.75), and *Staphylococcus* at a 5% prevalence filter (q = 0.07) and at genus and family level (Fig. 2C).

**Table 1.** Candidate taxa and their evidence profile.

| Genus | Direction in MDA | Streams filled | Partial MCPS | Assessable in JHH |
|---|---|---|---|---|
| *Saccharopolyspora* | Protective | 4 of 7 | 0.766 | Yes |
| *Collinsella* | Harmful | 4 of 7 | 0.758 | No |
| *Corynebacterium* | Harmful | 4 of 7 | 0.707 | No |
| *Staphylococcus* | Protective | 4 of 7 | 0.672 | No (not detected) |

Two of the four, *Staphylococcus* and *Corynebacterium*, are skin-associated genera; the source study listed species groups of both among the taxa it filtered as contaminants (Table S2C of ref. 21), and *Corynebacterium* is among the genera found in DNA extraction blanks (6). *Saccharopolyspora* is best known from compost, straw and hay, where *S. rectivirgula* causes farmer’s lung (22); its presence in tumor tissue is unexpected but is not by itself evidence of contamination.

### Original signature taxa

All four genera of the original prognostic signature (21) were present in the reprocessed data, but 53 of the 57 ASVs assigned to them fell below the 10% prevalence filter (Supplementary Table 6; Supplementary Text, Note S1). *Saccharopolyspora* retained two ASVs, both protective and both significant after correction: the nominated candidate, bc0acef0 (hazard ratio [HR] 0.735, FDR 0.021), and 706a4638 (HR 0.670, FDR 0.023). After chloroplast and date adjustment (below), 706a4638 remained nominally significant (HR 0.758, 95% confidence interval [CI] 0.602 to 0.955, p = 0.019). *Pseudoxanthomonas* retained one ASV (HR 0.687, FDR 0.075). *Streptomyces* retained none; in an exploratory genus-level model it was protective unadjusted (HR 0.760, p = 0.003) but not after adjustment (HR 0.963, p = 0.73). *Bacillus* showed no association at ASV or genus level, and no ASV in the dataset carries a species assignment (the classifier was trained on full-length 16S; Supplementary Text), so *B. clausii* could not be audited at species level. This audit was run after the main results were known.

### Chloroplast-assigned reads track survival group

Chloroplast-assigned reads are not bacterial, and their abundance may mark material from outside the tumor. Every one of the 21 MDA long-term survivors carried chloroplast reads, while 13 of the 21 short-term survivors carried none (Fisher’s exact p = 1.6 × 10⁻⁵; Fig. 3A and B). As a single predictor, chloroplast fraction had an apparent concordance index (C-index) of 0.727 (95% CI 0.64 to 0.81; Fig. 3D), close to that of the leading candidate (0.732, 0.65 to 0.81). The candidate’s value is inflated by its selection on these same data, and neither value estimates prognostic performance in an unselected series. All 13 patients without chloroplast reads died within 52 months, against 19 of 29 with them (log-rank p = 3.3 × 10⁻⁶; Fig. 3C), although sampling at the two survival extremes exaggerates this separation. Collection era also differs between the groups (median collection year 2000 for short-term and 2007 for long-term survivors; exact Mann-Whitney p = 0.0003, 0.0006 with the normal approximation; Fig. 3E), and chloroplast fraction rises with collection date (Spearman rho = 0.36). The association is not explained by era alone. Within collection eras, chloroplast reads were present in 5 of 5 long-term and 7 of 15 short-term survivors collected in 1999 to 2003, and in 16 of 16 and 1 of 6 collected in 2004 to 2014 (exact stratified test p = 1.2 × 10⁻⁵; Supplementary Table 7C). The same pattern appeared at Johns Hopkins, which carries no survival times and did not enter the Cox screen (13 of 15 long-term against 2 of 9 short-term survivors; Fisher p = 0.003). Sequencing depth did not differ by survival group (MD Anderson medians 42,329 and 23,953 reads for long- and short-term survivors; Wilcoxon p = 0.32).

**Fig. 3.**
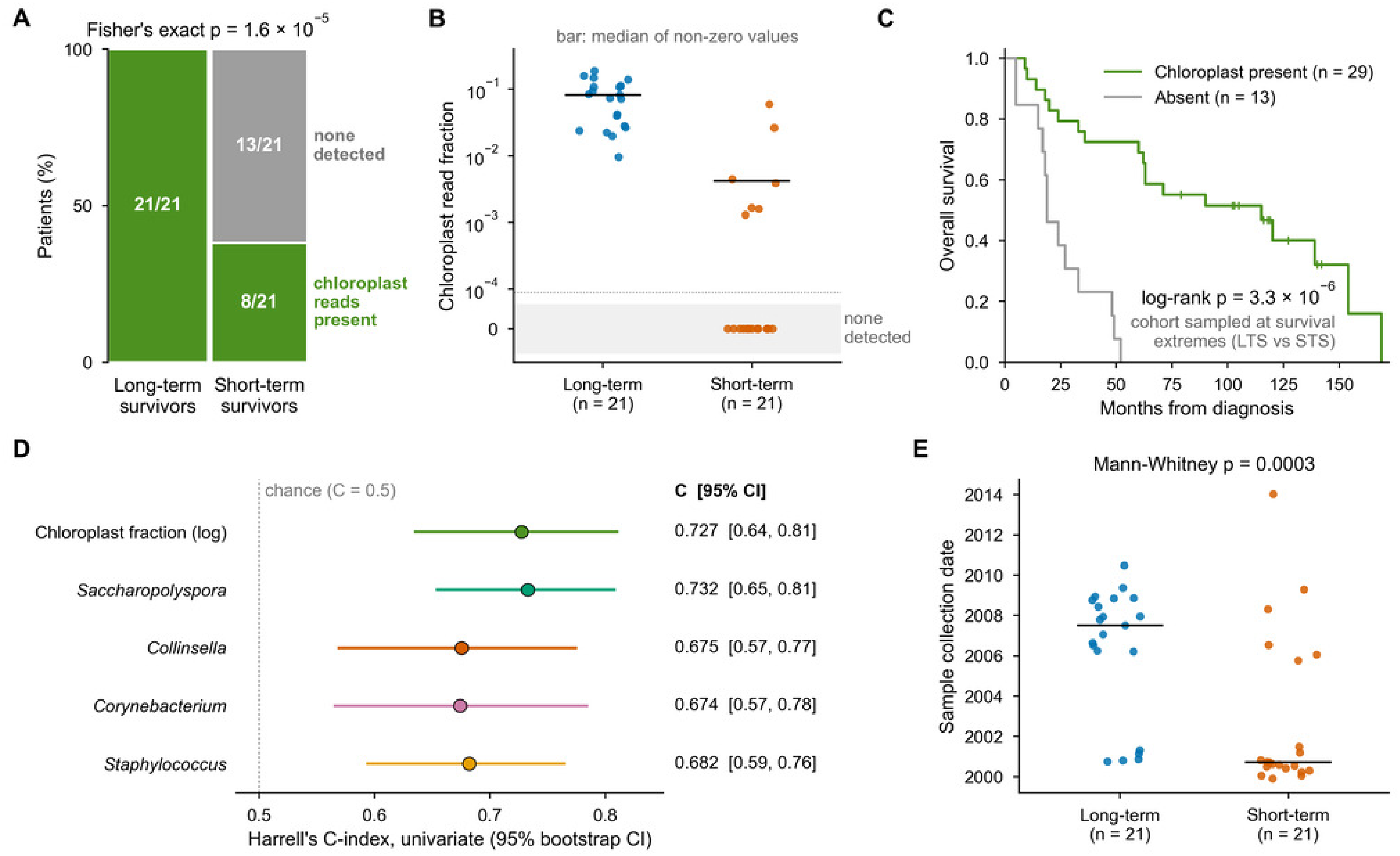
Chloroplast-assigned reads track survival group and show similar apparent concordance to the leading candidate. All panels use the MDA discovery cohort of PRJNA542615 after the 1,000-read depth filter: n = 42 patients (21 long-term survivors, LTS; 21 short-term survivors, STS), 32 deaths. One STS sample (SRR9072080, 962 reads) falls below the filter and is excluded, as in the main analysis. Chloroplast reads are ASVs assigned to the order Chloroplast and were removed before any taxon was tested; here they are counted from the unfiltered ASV table as a fraction of each sample’s total reads. (A) Mosaic plot of chloroplast detection by survival group. Column width is proportional to group size and fill height to the share of patients with at least one chloroplast read. All 21 LTS samples carry chloroplast reads, against 8 of 21 STS samples (two-sided Fisher’s exact test, p = 1.6 × 10⁻⁵). (B) Chloroplast read fraction for every patient (log10 scale). Patients with no chloroplast reads are drawn in a separate gray band at the bottom rather than at an arbitrary pseudocount. Black bars mark the median of non-zero values (LTS 0.082, n = 21; STS 0.0042, n = 8). Points are horizontally jittered. (C) Kaplan-Meier estimates of overall survival (OS_Months as deposited; Riquelme et al. define OS from diagnosis), split by chloroplast presence (present, n = 29, 19 deaths; absent, n = 13, 13 deaths). Ticks mark censored patients. Log-rank p = 3.3 × 10⁻⁶. Because the cohort was sampled at the two survival extremes, this separation overstates what would be seen in an unselected series. (D) Harrell’s C-index from univariate models for log10 chloroplast fraction and the CLR abundance of each of the four candidate ASVs, with 95% percentile bootstrap intervals (2,000 resamples of patients; risk direction fixed from the full-data Cox coefficient). Chloroplast alone gives C = 0.727 (0.64 to 0.81), similar to the best candidate, *Saccharopolyspora* (0.732; 0.65 to 0.81). The dashed line marks C = 0.5. These are apparent C-indices in an outcome-selected cohort, not estimates of prognostic performance in an unselected population, and similar values do not establish equivalent predictive performance. (E) Sample collection date by survival group, every patient shown, black bars at the median (LTS 2007, STS 2000; two-sided exact Mann-Whitney U test, p = 0.0003; 0.0006 with the normal approximation). Most STS samples were collected in 1999 to 2001, most LTS samples in 2006 to 2010, so collection era differs between the survival groups; collection date is not a measured storage-duration effect. Chloroplast fraction rises with collection date (Spearman rho = 0.36, p = 0.020). Statistical tests are two-sided and unadjusted. Source data: Fig3_source_data.xlsx.

Organelle reads are routinely filtered out before analysis, so their relationship to clinical outcome is rarely examined.

The candidates track this signal. *Saccharopolyspora* showed the strongest correlation with chloroplast fraction (Spearman rho = 0.504 across all 66 samples; 0.558 in MDA). Shared technical, environmental or biological factors could each produce this pattern; these data cannot distinguish them.

Most chloroplast-assigned reads are plant plastid sequence. All 53 chloroplast-assigned ASVs (152,592 reads) had a hit in RefSeq plastid genomes, and 46 met the identity and coverage rule fixed before the search. The two that carry 90.7% of these reads, 7911816f and 827992b2, are identical over the full amplicon to flowering-plant plastid 16S, and their best bacterial matches, both cyanobacterial, reached only 87.0% and 87.8% identity; the V4 region does not identify the plant. Forty-three ASVs passed both written validation rules (Methods). Restricting the chloroplast fraction to these, or to two slightly larger validated sets, left the Fisher test unchanged (p = 1.6 × 10⁻⁵) and the chloroplast-only Cox model essentially unchanged (Supplementary Table 3; Supplementary Text, Note S2).

Most of the signal sits in one ASV. 7911816f holds 61% of chloroplast reads; in the 42 analyzed MDA patients it is present in 20 of 21 long-term and 5 of 21 short-term survivors (Fisher p = 3.4 × 10⁻⁶). The second, 827992b2, is a single-sample event: 44,915 of its 44,936 reads are in one MDA short-term survivor, where it makes up 77% of all reads. Presence is not carried by either alone. Without 7911816f, chloroplast reads are still present in 18 of 21 long-term and 4 of 21 short-term survivors (p = 3.2 × 10⁻⁵).

### Candidate associations depend on chloroplast adjustment

The original adjustment entered chloroplast fraction as a linear term, and under it all four candidates kept their survival association. That result did not hold up. Entered linearly, chloroplast fraction did not itself predict survival (p = 0.102), whereas the log, binary and rank forms all did (p = 3.4 × 10⁻⁶, 4.0 × 10⁻⁵ and 2.1 × 10⁻⁵; Fig. 4B). The fractions were strongly right-skewed, with 13 of 42 values equal to zero, and among the one-coefficient forms the log form had the lowest partial Akaike information criterion (AIC; 169.84, against 190.82 for linear).

**Fig. 4.**
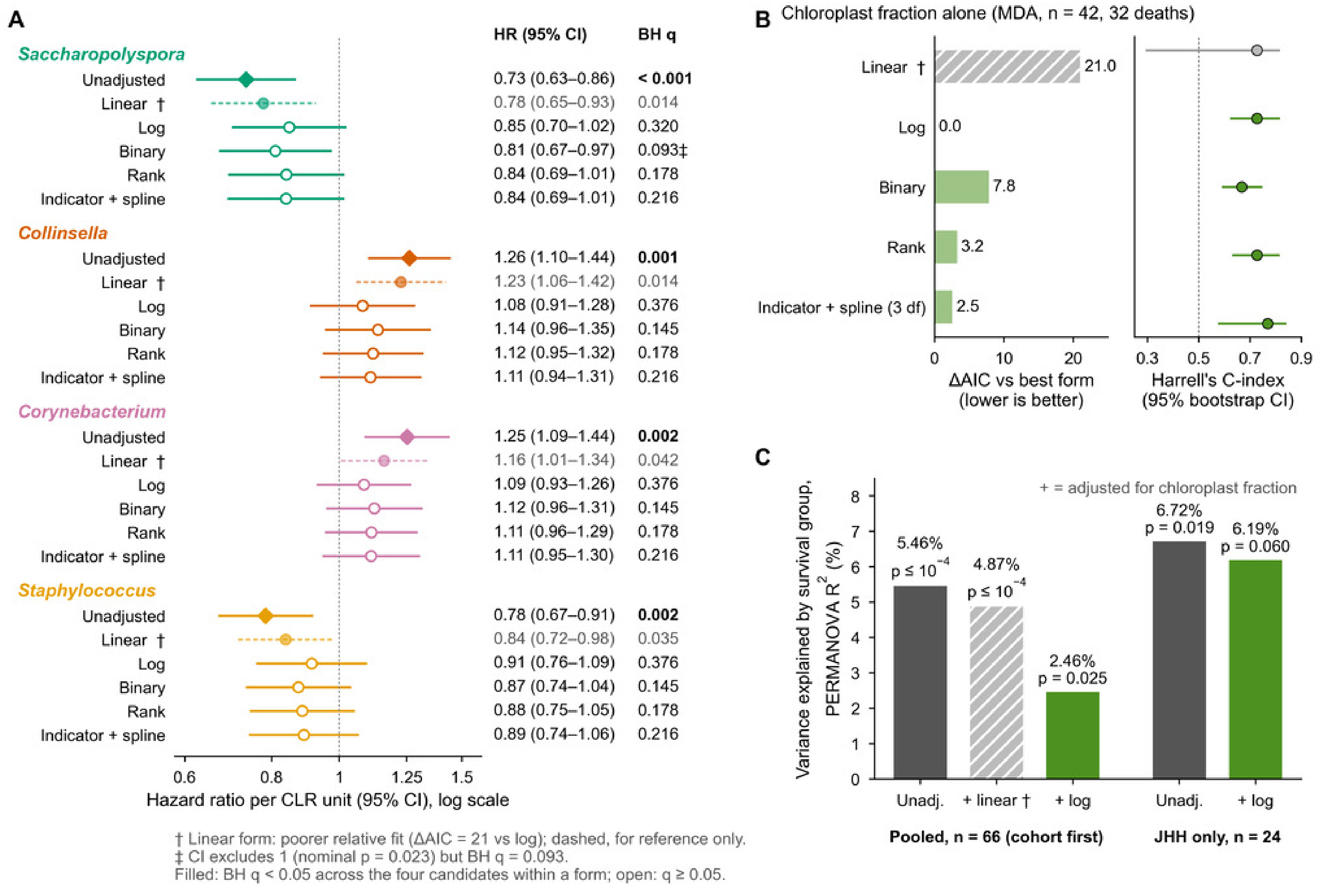
Candidate associations are sensitive to how chloroplast content is entered in the model. (A) Hazard ratio per CLR unit and 95% Wald CI for each candidate ASV in the MDA cohort (n = 42, 32 deaths), unadjusted (diamonds) and adjusted (circles) for chloroplast fraction entered in five forms. The linear, log, binary and rank models each include the chloroplast term plus collection date (years). The indicator + spline model includes a presence indicator, a natural cubic spline of chloroplast fraction (one interior knot at the median of non-zero values, 0.060) and centered collection year; it has five parameters on 32 events and is a robustness check, not a primary model. Log form: log10(fraction + 10⁻⁴). Rank form: rank divided by n. BH q is the Benjamini-Hochberg adjusted p across the four candidates within each form. Filled symbols mark q < 0.05. The linear form (†, dashed) is shown for reference only: chloroplast entered linearly does not predict survival (p = 0.10) and fits 21 AIC units worse than the log form (panel B), so adjusting for it in this form leaves the chloroplast-survival relationship largely unmodeled. Across the log, binary, rank and indicator-plus-spline models, all four candidate q-values were at least 0.093; these are exploratory, post-selection coefficient tests. For *Saccharopolyspora* under the binary form (‡), the CI excludes 1 (HR 0.81, 0.67 to 0.97; nominal p = 0.023) but q = 0.093. The log form was adopted after the linear result was seen and is reported as a documented correction, not a prespecified analysis; the indicator + spline model was written down before it was fitted, after the earlier adjustment results had been reviewed. (B) Chloroplast fraction alone as a predictor of MDA survival under each form. Left, ΔAIC relative to the best-fitting form (log; AIC 169.8). Right, Harrell’s C-index with 95% percentile bootstrap CIs (1,000 resamples of patients, model refitted in each). Linear, log and rank forms rank patients identically (C = 0.727) because these fitted effects share a direction and the transformations preserve ordering; their likelihoods and implied hazard relationships differ. The spline C-index (0.769) is in-sample and has three parameters, so it is optimistic. The wide linear CI reflects a coefficient whose sign is unstable across resamples. The archived AIC of 168.78 used an offset of half the smallest non-zero fraction (6.5 × 10⁻⁴); the log base does not affect AIC (Supplementary Fig. 3). (C) Variance in community composition explained by survival group (PERMANOVA R², Aitchison distance on the CLR-transformed filtered table, 9,999 permutations, terms tested sequentially with survival group last). Pooled cohort (n = 66): survival group after cohort, then after cohort plus linear (†) or log chloroplast fraction. JHH only (n = 24): survival group alone and after log chloroplast fraction. Adjusting for log chloroplast more than halves the pooled survival-group R² (5.46% to 2.46%); the linear term barely moves it (4.87%). In JHH, which contributed to the pooled Wilcoxon screen but not to the Cox screen, R² falls from 6.72% to 6.19% and p rises from 0.019 to 0.060. Restricting permutations within hospital leaves every R² unchanged and gives p = 0.0135 for survival group after cohort and log chloroplast (0.0248 unrestricted). p ≤ 10⁻⁴ is the smallest value attainable with 9,999 permutations. Hazard ratios were refitted in lifelines (Efron ties) and reproduce every archived p-value. Source data: Fig4_source_data.xlsx.

We therefore adopted the log form for adjustment. This was a post hoc correction, made after the linear result was seen, and we report it as such; the comparison used chloroplast-only models with no candidate term. Under the log form, no candidate remained nominally significant (*Saccharopolyspora* HR 0.847, 95% CI 0.704 to 1.020, p = 0.080, against 0.735, 0.625 to 0.863 unadjusted; p = 0.29 to 0.38 for the other three; Fig. 4A and Table 2). Under the binary form, *Saccharopolyspora* stayed nominally significant (p = 0.023), although not after correction across the four candidates (q = 0.093). Chloroplast alone stayed significant at every log offset from 10⁻³ to 10⁻⁶, and no candidate reached p < 0.05 at any offset, although *Saccharopolyspora* came close at the smallest (p = 0.052; Supplementary Fig. 3).

**Table 2.**
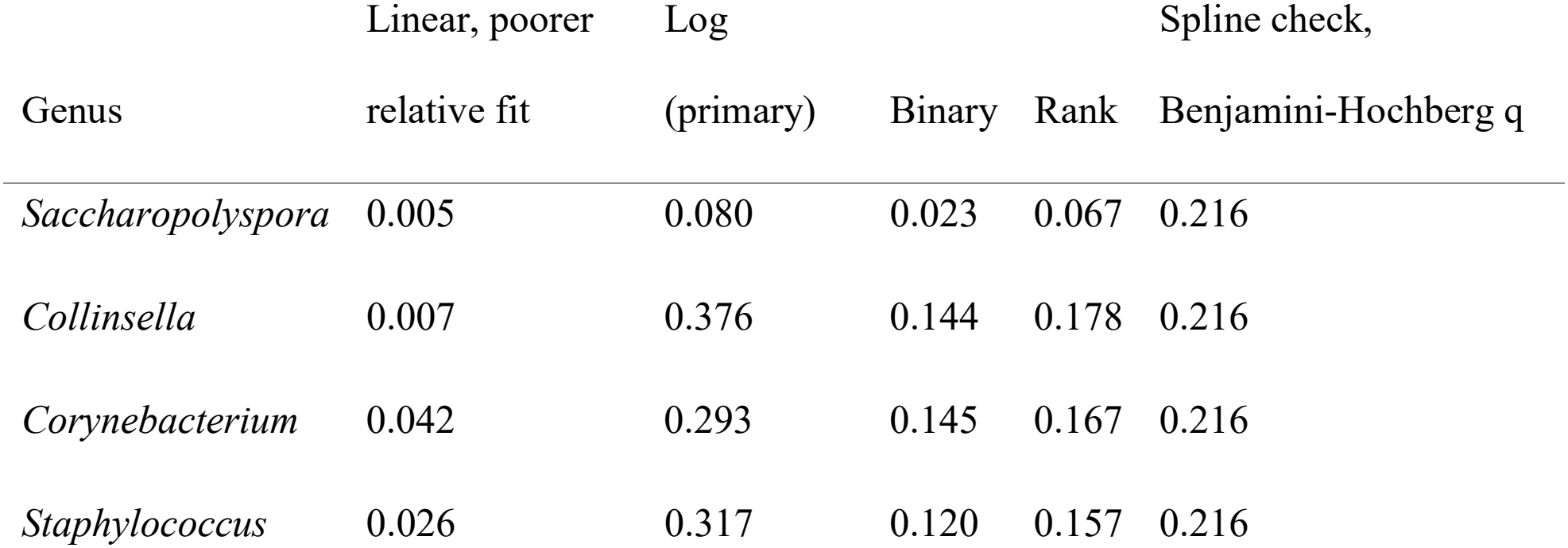
Candidate survival p-values by chloroplast adjustment form (MDA, 42 patients, 32 deaths). Linear, log, binary and rank columns are raw Cox model p-values for the candidate term, adjusted for chloroplast fraction and collection date but not for multiplicity; the spline column is a Benjamini-Hochberg q across the four candidates. The chloroplast-only linear model had partial AIC 21 units higher than the log model; a lower AIC indicates better relative fit, not adequate confounder control.

As a robustness check of the form choice, we ran a model whose specification was written down on 9 November, after the earlier adjustment results had been reviewed but before this model was fit: candidate plus a chloroplast presence indicator, a natural cubic spline of chloroplast fraction and centered collection year. All four candidates had Benjamini-Hochberg q = 0.216 (raw p 0.068 to 0.216). With five degrees of freedom on 32 events this model is a robustness check, not a new primary analysis, and its q-values do not show that the candidates lack an effect.

Because the chloroplast signal sits largely in one ASV, we refitted the log-adjusted model with the chloroplast fraction defined five ways; this analysis was not specified in advance (Supplementary Table 4). Adjusting for 7911816f alone attenuated *Saccharopolyspora* further (HR 0.902, 95% CI 0.740 to 1.100, p = 0.31), while removing 7911816f from the fraction restored nominal significance (0.789, 0.655 to 0.951, p = 0.013). 7911816f is also where the chloroplast signal’s own association with survival sits: on its own it predicts survival at p = 9.2 × 10⁻⁷, while the other 52 chloroplast ASVs together reach p = 0.016. Removing it therefore removes most of the variable being adjusted for. The attenuation of the *Saccharopolyspora* estimate is carried by this one plastid ASV. Its sequence validation supports keeping it in the covariate, but it does not show that adjusting for it isolates a bacterial effect, so we report this dependence as model sensitivity.

### Sparsity and influence

Because centered log-ratio (CLR)-transformed sparse features can come to track a phenotype through the sample geometric mean (9), we fitted two specifications committed in writing before fitting (Methods): presence/absence in place of CLR abundance, and CLR abundance with Shannon diversity as a covariate (Supplementary Table 5). No survival-group difference in Shannon diversity was detected in MDA (Wilcoxon p = 0.22), and adding it changed each adjusted estimate by 0.03 or less. Presence/absence preserved every candidate’s direction. After chloroplast and date adjustment, presence of *Collinsella*, *Corynebacterium* and *Staphylococcus* remained non-significant, but *Saccharopolyspora* presence did not (HR 0.299, 95% CI 0.113 to 0.790, p = 0.015; Benjamini-Hochberg q = 0.060 across the four candidates). That model violates proportional hazards (scaled Schoenfeld term p = 0.0255, global p = 0.0197), so its hazard ratio is a working-model summary, not a constant effect. The log-adjusted CLR estimate also rests on few patients. In leave-one-out refits its p ranged from 0.023 to 0.156, with 39 of 42 refits above 0.05, while every hazard ratio stayed below 1 (0.791 to 0.872), so single patients move the nominal significance, not the direction of the estimate (Supplementary Fig. 5; Supplementary Text, Note S3).

Taken together, the *Saccharopolyspora* association is neither explained by the chloroplast signal nor cleanly separable from it in this cohort. *Saccharopolyspora* presence separates the survival groups as sharply as chloroplast presence (17 of 21 long-term versus 1 of 21 short-term survivors in MDA; Fisher p = 7 × 10⁻⁷), and 17 of the 18 *Saccharopolyspora*-positive patients also carry 7911816f. Because the two co-occur this often in a small outcome-selected cohort, the coding of each changes which appears to carry the survival signal. We therefore treat *Saccharopolyspora* as unresolved rather than as explained by the confound, and we claim neither a survival association nor its absence. *Collinsella*, *Corynebacterium* and *Staphylococcus* were attenuated under every Cox specification.

### Survival group as a binary outcome

Because the cohort was sampled at the survival extremes, we also fitted penalized (Firth) logistic models of long- versus short-term survival, an analysis added after internal review (Supplementary Table 7B). In MD Anderson, adjusted for log chloroplast fraction and collection date, *Saccharopolyspora* CLR abundance kept a nominal association with long-term survival (odds ratio 1.68 per CLR unit, 95% CI 1.10 to 3.28, p = 0.017; Benjamini-Hochberg q = 0.067 across the four candidates); the other three did not (CLR p = 0.055 to 0.68), although *Staphylococcus* presence reached p = 0.040 (q = 0.081). Across all 66 samples, with cohort in place of collection date, which is missing for Johns Hopkins, the *Saccharopolyspora* estimate was stronger (odds ratio 1.94, 1.34 to 3.24, p = 1.5 × 10⁻⁴), and *Staphylococcus*, which was not detected at Johns Hopkins, reached p = 0.014. Johns Hopkins samples entered the nomination screen, so these pooled estimates are not independent of the selection. Every model fitted for the *Saccharopolyspora* ASV is listed in one specification table (Supplementary Table 7A): all 26 estimates point toward longer survival, and 15 have p below 0.05. The logistic results agree with the reading above: the association weakens under some codings of the chloroplast confound and not under others, and these data do not resolve it.

At the community level, survival group explained 5.46% of Aitchison-distance variation after cohort was entered (permutational multivariate analysis of variance [PERMANOVA], 9,999 permutations). Adjustment for log chloroplast fraction cut this to 2.46% (Fig. 4C), but the term stayed significant (p = 0.025 with unrestricted permutations, 0.014 with permutations restricted within hospital). The biological or technical origin of this residual association is not resolved here. No survival-group difference in within-group dispersion was detected (permutational test of multivariate dispersion [PERMDISP], p = 0.67 pooled), but dispersion differed by hospital (p = 0.0002), which bears on any pooled analysis of this cohort (Supplementary Text, Note S4).

At JHH, only the *Saccharopolyspora* ASV was detected in at least 25% of samples (9 of 24), the threshold for an assessable comparison, a rule set on 4 November after the MD Anderson results existed. It was higher in long-term survivors, as in MDA (Wilcoxon p = 0.049, an exploratory, post-selection comparison not adjusted for multiplicity or chloroplast fraction; Supplementary Fig. 4). Because JHH samples also entered the pooled nomination screen, this is not independent validation. We describe the other three as not assessable at the second site, not as failing replication.

### The evidence gate withholds admission

Each candidate filled four of seven MCPS streams: contamination robustness, functional plausibility, clinical consistency and label-permutation control. Functional plausibility was capped at 0.5 because it rests on PICRUSt2 prediction alone, and every candidate received the same value. Spatial co-localization, host-response coupling and external validation could not be assessed and are blank. Partial MCPS ranged from 0.672 to 0.766 (Table 1), which places *Saccharopolyspora* and *Collinsella* in the tentative high tier and the other two in the moderate tier. These scores carry no evidence beyond the nomination screen: contamination robustness and label-permutation control re-test the univariate Cox association, clinical consistency rescales the nomination q-values and is therefore positive for any nominated taxon, and functional plausibility is identical for all four. The gate withholds admission for all four on two grounds: three of seven streams are unassessed, and the chloroplast confound is unresolved (Fig. 6A). Two features of this profile need stating. The contamination robustness score of 1.0 means only that a candidate stays nominally significant in a univariate Cox model across seven filtering setups (Methods); it includes no chloroplast adjustment, which is why it can sit beside the loss of significance in Fig. 4. And the candidates’ ranking held in all 10,000 weight perturbations, but only clinical consistency and label-permutation control differ between candidates, and both re-test the same survival association, so a stable ranking is not a well-supported one (Fig. 6B). Tier membership, by contrast, did depend on the weights.

### Spatial profiling provides one eligible candidate test

To fill the spatial stream we screened public PDAC spatial datasets against written eligibility criteria, committed before the selected cohort was processed; one section had been evaluated earlier as a pilot (Methods). One dataset qualified: poly-A capture Visium of primary tumors and metastases from 13 patients who underwent rapid autopsy (GSE274557) (23); the post-mortem interval was up to 4 hours, so post-mortem bacterial spread is a further possible source of tissue-associated reads. Of 57 sections, we excluded 2 patient-derived xenografts, 5 with too few off-tissue or tissue spots, 5 that failed host-alignment quality control (QC) and 1 with unreadable barcodes, leaving 44 tested sections (Fig. 5A).

**Fig. 5.**
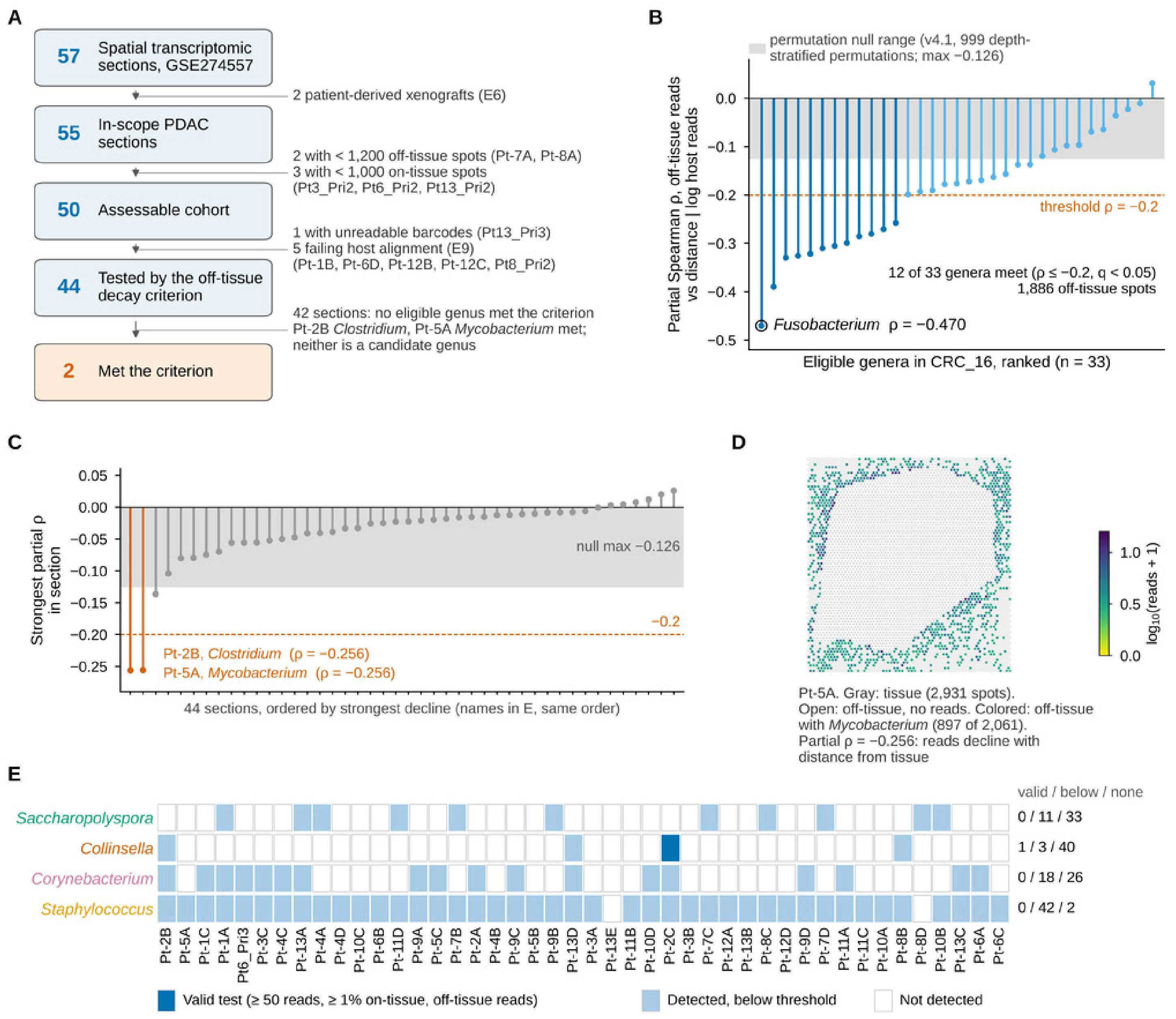
Spatial profiling provides one eligible candidate test. (A) Cohort flow for GSE274557 (10x Visium, poly(A) capture). Exclusion codes refer to the prespecified scoring procedure. E6, patient-derived xenografts. Geometry rules: at least 1,200 off-tissue and 1,000 on-tissue spots. Pt13_Pri3 was blanked because its barcode reads could not be matched to the Visium v1 whitelist (3.7% of reads matched; library type unresolved; amendment 16). E9, more than 15% of reads unmapped to the human genome after host alignment. Pt-1A, the pilot section, was re-run under v4.1 on 19 November and is included among the 44. (B) Positive control. CRC_16 (colorectal cancer), processed through the same pipeline (v4.1). Each lollipop is one genus that passed eligibility (at least 50 reads and at least 1% on-tissue prevalence; n = 33). The y axis is the partial Spearman correlation between a genus’s reads in each off-tissue spot (n = 1,886) and that spot’s distance from the nearest tissue spot, conditioned on log host reads per spot. Dark blue: genus meets the criterion (ρ ≤ −0.2 and BH q < 0.05 within section; 12 of 33). *Fusobacterium* declines most steeply (ρ = −0.470). The gray band spans the permutation null for CRC_16: 999 permutations of distance within deciles of log host depth, computed under the final pipeline (v4.1) on the same section: strongest chance decline −0.126 (5th percentile −0.094). Permuting distance freely gives −0.095, and no permutation under either null produced a genus meeting the criterion. (C) Strongest partial ρ in each of the 44 tested PDAC sections, ranked. The dashed line marks the −0.2 threshold and the gray band the CRC_16 null range. Section names are given in panel E, in the same order. Two sections meet the criterion: Pt-2B (*Clostridium*, ρ = −0.256) and Pt-5A (*Mycobacterium*, ρ = −0.256). Both showed low alignment to GRCh38 in the host-read check (E10; 0.26% and 1.30% in local mode; Supplementary Fig. 1), which argues against misassigned human sequence. E10 addresses host escape only: reagent or environmental contamination remains consistent with both (Pt-5A reads, resolving to *Mycobacterium canettii*, are diffuse across 71% of spots; Pt-2B *Clostridium* reads are concentrated in 19% of spots). Neither genus is among the four candidates, and meeting the criterion does not establish colonization or residency. Pooling all 276 eligible genus-section tests from the 44 sections into one Benjamini-Hochberg family leaves the same two sections meeting the criterion; the next strongest decline is ρ = −0.136, so the effect-size threshold is binding. (D) Pt-5A, the section in which *Mycobacterium* met the criterion. Gray, tissue spots (2,931); open circles, off-tissue spots without reads; colored, the 897 of 2,061 off-tissue spots with reads, shaded by log10(reads + 1). The partial correlation recomputed from this per-spot table is ρ = −0.256, the value scored. (E) Testability of the four candidate genera across the 44 tested sections, in the same order as C. A cell is a valid test only if the genus passed the eligibility rule in that section, including off-tissue presence. Across all 176 cells there is one valid test: *Collinsella* in Pt-2C, ρ = +0.08 (q > 0.99 for the one-sided test of decline), which does not meet the criterion. Counts across the 44 sections, in the panel’s order (valid test / below threshold / not detected): *Saccharopolyspora* 0 / 11 / 33, *Collinsella* 1 / 3 / 40, *Corynebacterium* 0 / 18 / 26, *Staphylococcus* 0 / 42 / 2. Sections that failed E9, including Pt-1B, do not enter the count; Pt-1A is included from its 19 November v4.1 re-run. Because poly(A) capture retains little bacterial RNA, “not detected” means not measurable, not absent. Source data: Fig5_source_data.xlsx.

**Fig. 6.**
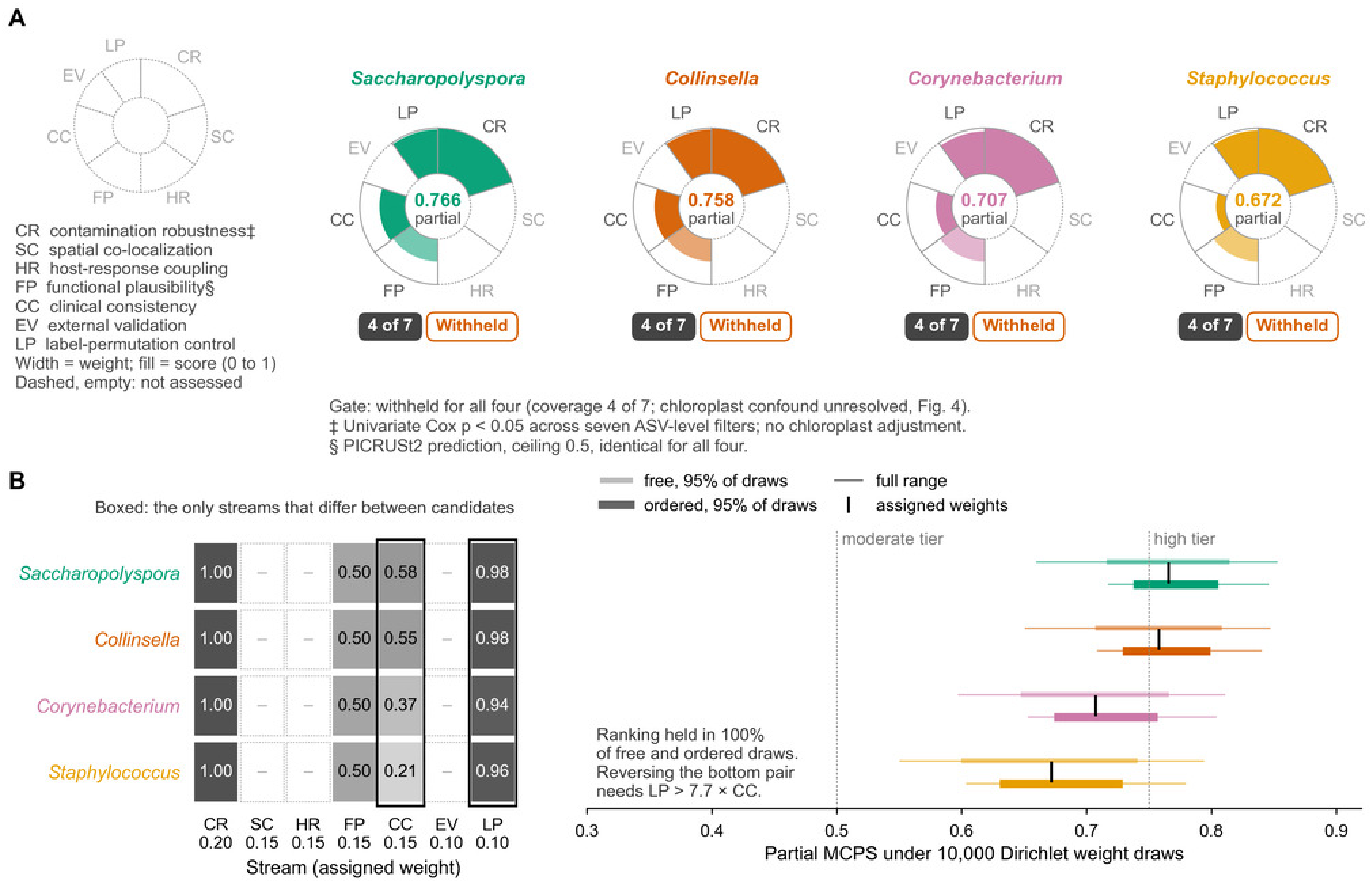
All four candidates are withheld. (A) Evidence wheels. Each wheel has seven sectors, one per MCPS evidence stream, with sector width proportional to the assigned stream weight (CR, contamination robustness, 0.20; SC, spatial co-localization, 0.15; HR, host-response coupling, 0.15; FP, functional plausibility, 0.15; CC, clinical consistency, 0.15; EV, external validation, 0.10; LP, label-permutation control, 0.10). Fill radius shows the stream score from 0 (inner ring) to 1 (outer ring). Streams that could not be assessed are drawn as empty dashed sectors and are not scored as zero. The center value is the partial MCPS. The dark badge gives coverage and the outlined badge the gate verdict. All four candidates are withheld, because coverage is 4 of 7 and the chloroplast confound is unresolved (Fig. 4). ‡ Contamination robustness measures whether each candidate stays nominally significant in a univariate Cox model across seven ASV-level filtering setups (Methods), not the Fig. 2C grid; it does not include adjustment for chloroplast fraction, so a score of 1.0 is compatible with the loss of significance in Fig. 4. § Functional plausibility is a PICRUSt2 prediction with a prespecified ceiling of 0.5, identical for all four candidates. (B) Weight sensitivity. Left, the evidence matrix; only clinical consistency and label-permutation control differ between candidates (boxed). Right, partial MCPS across 10,000 Dirichlet draws of the seven weights (alpha = 20 × 7 × assigned weight, a total concentration of 140, centered on the assigned weights), under a free scheme and an ordered scheme that keeps only draws preserving the assigned ordering of stream weights (acceptance 33%). Thick bars span the central 95% of draws, thin lines the full range and black ticks the score at the assigned weights. Dashed lines mark the tentative moderate (0.50) and high (0.75) tiers. The ranking holds in 100% of draws under both schemes. This shows that the ranking was unchanged across the examined perturbations, not that it is well supported: clinical consistency and label-permutation control are the only streams that differ, both re-test the same survival association, they agree on every pair but the bottom two, and reversing that pair would need label-permutation control weighted more than 7.7 times clinical consistency. Tier membership does depend on the weights: *Staphylococcus* and *Corynebacterium* rise above 0.75 in some draws, and *Saccharopolyspora* and *Collinsella* fall below it under both schemes (ordered-scheme 2.5th percentiles 0.738 and 0.729). The draws are those written by 13a_mcps_weight_sensitivity.Rmd in the code release. Source data: Fig6_source_data.xlsx.

The test, which we call the off-tissue decay criterion, asks whether a taxon’s reads in off-tissue spots decline with distance from tissue, the pattern expected if reads spread outward from tissue and not expected for material spread evenly across the slide. It is a one-sided partial Spearman correlation conditioned on log host reads per spot, with Benjamini-Hochberg q < 0.05 and a minimum decline of rho ≤ −0.2. The rule was calibrated on a colorectal cancer section (CRC_16) from the study of Galeano Niño et al. (24) before any pancreatic section was scored. In that section 12 of 33 eligible genera met the criterion, led by *Fusobacterium* (rho = −0.470), while no permutation of distance produced a genus meeting it: the strongest chance decline was −0.095 with distance permuted freely among off-tissue spots and −0.126 with distance permuted within deciles of log host depth (999 permutations each; Fig. 5B). Neither permutation preserves spatial autocorrelation among neighboring spots, so these are conditional null diagnostics, not spatially exact error rates. A second positive control (OSCC_2) recovered four of six expected genera and matched the authors’ per-spot *Fusobacterium* counts (Spearman 0.924), but tissue positions were unavailable, so it could not test the criterion itself (Supplementary Fig. 2).

Two of the 44 sections met the criterion: *Clostridium* in Pt-2B and *Mycobacterium* in Pt-5A (both rho = −0.256; Fig. 5C). In both, the driving reads showed low alignment to GRCh38 in the host-read check (0% end-to-end; 0.26% and 1.30% in local mode; Supplementary Fig. 1). This argues against misassigned host sequence but does not exclude contamination. Pooling all 276 eligible genus-section tests from the 44 sections into one Benjamini-Hochberg family left the same two sections meeting the criterion. The effect-size threshold, not q, was binding: the next strongest decline in any section was rho = −0.136. Corrections to the pooled test family are recorded in Supplementary Table 1 and Supplementary Text, Note S5.

Neither organism is a 16S candidate. For the candidates themselves, only one candidate-section pair had enough reads to be tested: *Collinsella* in Pt-2C (rho = +0.081; q > 0.99 for the one-sided test of decline), which did not meet the criterion (Fig. 5E). Across the 44 tested sections, *Saccharopolyspora* was not detected in 33 and detected below testable depth in 11, *Collinsella* in 40 and 3 (plus the one test), *Corynebacterium* in 26 and 18, and *Staphylococcus* in 2 and 42, a pattern compatible with low-level contamination, although not diagnostic of its source. We kept the spatial stream blank for all four, on the view that a single candidate-section test is too little to score a stream; this aggregation rule was set after the spatial results were known and is reported as a proposal. Given that standard Visium captures bacterial RNA poorly (25), we read the three untested candidates as untested, not absent.

## Discussion

None of the four survival-associated candidates in PRJNA542615 met the proposed bar for admission, and *Saccharopolyspora* remains unresolved. *Collinsella*, *Corynebacterium* and *Staphylococcus* were attenuated by chloroplast adjustment under every Cox specification we fitted. For *Saccharopolyspora*, the primary log-adjusted Cox estimate was not nominally significant (HR 0.847, 95% CI 0.704 to 1.020, p = 0.080), and 39 of 42 leave-one-out refits gave p above 0.05. Its presence term kept a nominal association after the same adjustment (p = 0.015, q = 0.060) under a proportional-hazards violation, a second *Saccharopolyspora* ASV from the post hoc audit kept an exploratory one (p = 0.019), an exploratory logistic model of survival group kept one (p = 0.017), and the estimate depended on how the chloroplast covariate was defined. In a small outcome-selected cohort, this dependence on representation and adjustment precludes a prognostic interpretation in either direction. The result does not show that PDAC tumors lack bacteria, and it does not show that Riquelme et al. were wrong about their biology. A recent consensus commentary sets out evidence standards for claims of tumor microbial presence, viability and causality (26). In our view, claims of absence deserve comparable rigor: a withheld candidate is not declared absent, and every stream we could not assess is reported as blank rather than as evidence against it.

Our scope differs from the original study’s. Our candidates overlap the published signature only at the genus *Saccharopolyspora*. We had no access to the validation cohort’s survival times or the fecal transplant experiments, and the deposited project contains no sequence data from the original study’s paraffin controls. Our conclusion is about what the deposited data can carry, which is why we describe this as re-interrogation rather than refutation.

### Where the chloroplast-assigned reads come from

The deposited data cannot identify the source of these reads. They could enter during extraction or sequencing, as analyses of reported dietary plant DNA in blood showed that contamination could explain the observations (27). They could also come from the patient: tobacco has been suggested as a source of plant-associated bacterial DNA in lung tumors (15), a PRISM analysis associated microbial detection in pancreatic tumors with greater smoking exposure (28), and diet is an untested possibility. Collection era or processing batch is a further possibility. Short-term survivor samples were collected earlier than long-term survivor samples, the public record does not tell us why, and collection date correlates with chloroplast fraction, which is why we carried it as a covariate. Plant plastid origin is supported at the sequence level for the dominant ASVs, but V4 cannot identify the plant, and sequence identity says nothing about how the DNA entered the sample. One of the two dominant ASVs is concentrated almost entirely in a single sample, which is consistent with a single contamination event there. The chloroplast signal is not evidence of tumor bacteria, and a candidate whose association depends on how it is adjusted for carries the same uncertainty.

These sources imply different roles for the covariate. If chloroplast reads mark a contamination or handling source that also deposits candidate reads, or proxy collection era, adjustment is appropriate; if they reflect a patient exposure related to prognosis, adjustment could remove real signal. We therefore report unadjusted and adjusted estimates side by side. One possibility deserves direct testing. *Saccharopolyspora* is best known from hay and compost (22), and 17 of the 18 *Saccharopolyspora*-positive MD Anderson patients also carry the dominant plant plastid ASV. A shared plant-derived source, whether a reagent, the environment or sample handling, would produce exactly this co-occurrence and would explain why adjusting for one changes the apparent association of the other. Extraction blanks or processing records from the original study could test it.

The pattern has a well-known precedent. A placental microbiome was widely reported until analyses with extensive controls showed that the signal was largely contamination and delivery-related exposure (29). Our case is narrower, but the lesson is similar: in low-biomass tissue, a strong group difference in a non-target signal should be explained before any target taxon is interpreted.

### The functional form of the adjustment

The most consequential choice in this analysis was how to enter chloroplast fraction. The adjustment was revised post hoc after the initial linear results were examined: under the linear form all four candidates kept nominal associations, and that form had the poorest relative fit of those compared. *Saccharopolyspora* remained nominally significant under the binary specification (p = 0.023; q = 0.093), while none of the four candidates met the four-candidate Benjamini-Hochberg threshold under the log, binary, rank or spline specifications. A lower AIC does not by itself show adequate confounder control, so we do not claim the conclusion is invariant to every reasonable form.

We also examined the sparsity concern raised by Austin and Korem (9). Their argument is that CLR-transformed sparse features track the sample geometric mean, so a phenotype linked to diversity can pass to sparse taxa; a subsequent reply discussed how this applies to earlier cancer-microbiome critiques (10). In the 42 MDA patients analyzed here no survival-group difference in filtered-table Shannon diversity was detected, adjusting for it changed the fitted candidate estimates little, and presence/absence models preserved every candidate’s direction. These checks do not exclude every compositional or sparsity-related mechanism, but the chloroplast 2×2 itself does not depend on any transform.

### What the framework adds

PDAC-EcoMap does not compete with recent recommendations for rigorous tumor-microbiome work (11–13); it proposes a way to organize the evidence they call for around a single decision, and its scores and tiers are provisional summaries, not probabilities that a candidate is genuine. A partial MCPS of 0.766 looks strong in isolation, but with three of seven streams blank and the main confound unresolved, the proposed gate withholds admission.

The spatial stream shows why the blank-not-zero rule matters. The spatial dataset provided only one eligible candidate-section test, which did not meet the criterion, and the two other genus-section pairs that met it do not establish microbial residency or exclude tissue-associated contamination. Standard Visium captures bacterial transcripts poorly (25), and low abundance, true absence and poor capture cannot be told apart here. Scoring the three untested candidates as zero would have treated that limitation as evidence against them. The stream is blank instead, and the single failed test is reported beside it.

### Limitations

- Survival times exist for one site only (42 patients, 32 deaths), the cohort is small and outcome-selected, and no independent survival cohort is available. The *Saccharopolyspora* ASV violated proportional hazards in the unadjusted model (scaled Schoenfeld p = 0.0091) and in the adjusted presence/absence model, and its adjusted estimate depends on single patients, so its hazard ratios are working-model summaries rather than constant effects (Supplementary Table 5; Supplementary Text, Note S6).
- Extraction-blank and paraffin-control sequence data were unavailable to this reanalysis, precluding direct control-based assessment with decontam (30) or the paraffin-control approach of Abe et al. (18). No score stream therefore uses observed controls; the label-permutation control stream tests the survival association against permuted survival labels and is not a contamination screen.
- The primary adjustment form was chosen post hoc. The off-tissue presence condition in the spatial eligibility rule, the spatial aggregation rule, the chloroplast fraction-definition analysis and the signature-taxa audit were also set or run after related results were known, and are reported as corrections or as exploratory (Supplementary Table 1).
- The candidate screen pairs two tests on overlapping samples, the pooled screen included JHH, and neither required concordant direction, so the later JHH comparison is not independent validation.
- Primer trimming before denoising was not recorded and has not been rerun from raw reads, so its effect on the results is unknown. The genus assignments of the candidates rest on a classifier trained on full-length 16S and have not been checked against reference sequences.
- The logistic models and the specification table were added after internal review. The pooled logistic estimates include Johns Hopkins samples that entered the nomination screen, and collection dates are missing for that cohort.
- A residual survival-group composition signal remains after adjustment, its biological or technical origin is unresolved, and dispersion differs by hospital.
- *Saccharopolyspora* presence and chloroplast presence co-occur frequently in this cohort (17 of the 18 *Saccharopolyspora*-positive patients carry the dominant plastid ASV), which limits precision and causal attribution.

### Evidence needed for reassessment

Independent resected PDAC cohorts with survival data, appropriate laboratory controls, bacterial-load measurements and in situ validation would address several current evidence gaps. Host-response coupling would require additional matched measurements, such as host transcriptomes from the same specimens. Candidate prioritization should then be reassessed under an explicitly documented decision rule and cohort-appropriate adjustment. Our result is a statement about the present evidence, and the framework is built to be rerun when better evidence arrives.

## Materials and Methods

Full methods, with the parameters, provenance and decision records summarized here, are given in the Supplementary Text.

### Prespecification and the analysis record

In the spatial stream, most decision rules were written into dated documents before the data they govern were analyzed; the exceptions are named in the text where they occur and listed in Supplementary Table 1. The 16S stream, which carries the survival analyses, was not prespecified in this sense. The spatial procedure, the dataset eligibility screen and the numbered amendments are held in a git repository, and for most amendments the commit history dates the rule against its result. The 16S notebooks were not under version control during analysis; for these, the dated rule statements inside the notebooks are the record.

### 16S rRNA gene data and processing

We downloaded 136 paired-end FASTQ files (68 samples) from SRA project PRJNA542615 (21), which covers the 16S rRNA gene V4 region (515F/806R primers) sequenced on an Illumina MiSeq at 2 × 250 bp. Reads were imported into QIIME2 (framework 2024.10.1) (31) and denoised with DADA2 (32). Taxonomy was assigned with a SILVA 138.1 naive Bayes classifier (33) trained on full-length 16S reference sequences. Primer trimming took place before import and its settings were not recorded.

Chloroplast (53) and mitochondrial (352) ASVs were removed by taxonomy before prevalence filtering, and three unassigned ASVs that matched human genomic DNA in a BLAST search were also removed. Chloroplast fraction per sample, chloroplast-assigned reads divided by the sample’s reads across all 3,104 ASVs before any filtering, was kept as a covariate. ASVs present in at least 10% of samples were retained and CLR transformed with the microbiome R package, which adds half the smallest non-zero count before taking logs.

### Chloroplast ASV validation

The 53 chloroplast-assigned ASV sequences were searched with blastn 2.13.0+ (34) against RefSeq plastid genomes (release 238) (35) and, separately, against the NCBI 16S_ribosomal_RNA database of bacterial and archaeal reference sequences. An interpretation rule was fixed in writing before each search. An ASV was confirmed as plastid if its best plastid hit had at least 97% identity over at least 90% of the query, and confirmed against bacterial competition if that identity exceeded the best bacterial hit’s by at least 3 percentage points with both hits covering at least 90% of the query. Forty-six ASVs passed the first rule and 43 of those passed the second. Two more returned no bacterial hit, a case the written rule did not cover, and were counted as passing; the strict 43-ASV set was examined as a sensitivity analysis (Supplementary Table 3).

### Candidate nomination

Overall survival was taken from the deposited OS_Months field, and the event was death as coded in the deposited Death field. For each of the 121 retained ASVs we fitted a Cox proportional hazards model of overall survival on CLR abundance in MDA (42 patients, 32 deaths) and applied Benjamini-Hochberg correction (q < 0.05). Separately, we compared CLR abundance between long-term and short-term survivors across all 66 analyzed samples with a Wilcoxon rank-sum test, also corrected (q < 0.05). ASVs significant in both screens were taken forward as candidates. The screen is exploratory. Proportional hazards were tested with scaled Schoenfeld residuals (cox.zph), and the four *Saccharopolyspora* (bc0acef0) specifications were also examined with dfbeta influence and leave-one-out refits (Supplementary Fig. 5; Supplementary Table 5). For the audit of the original signature, ASVs assigned by exact genus name to *Pseudoxanthomonas*, *Streptomyces*, *Saccharopolyspora* and *Bacillus* were traced through each filter, and the retained ASVs were refitted with and without chloroplast and date adjustment, alongside an exploratory genus-level model.

### Confound analysis

Technical variables (chloroplast fraction, sequencing depth, collection date) were compared between survival groups with Wilcoxon tests, and chloroplast presence with Fisher’s exact test. Chloroplast fraction was entered into Cox models in four forms: linear, log10 with a 10⁻⁴ offset for zeros, binary presence, and rank. Candidate models were adjusted for chloroplast fraction and collection date. The log form was chosen as primary by AIC of chloroplast-alone models after the linear result had been seen; the choice did not use candidate results, but it is post hoc. The spline robustness model (candidate, chloroplast indicator, natural cubic spline of chloroplast fraction with one interior knot at the median non-zero value, and centered collection year, with Benjamini-Hochberg correction across candidates) was specified on 9 November before it was fitted, but after the earlier adjustment results had been seen.

Community-level association was tested by PERMANOVA (vegan adonis2) on Aitchison distance with sequential terms, cohort entered first, then log chloroplast fraction, then survival group, with 9,999 permutations, both unrestricted and restricted within hospital. Dispersion was tested with betadisper and permutest (9,999 permutations).

Added after internal review: Firth-penalized logistic regression (R package logistf) of long- versus short-term survival was fitted for each candidate in MD Anderson, adjusted for log chloroplast fraction and collection date, and in all 66 samples, adjusted for cohort and log chloroplast fraction, with Benjamini-Hochberg correction across the four candidates within each specification. Chloroplast presence by survival group was tested within collection eras (1999 to 2003 and 2004 to 2014) with an exact conditional test (mantelhaen.test), and at Johns Hopkins with Fisher’s exact test.

The log-adjusted candidate model was also refitted with the chloroplast fraction computed from all 53 ASVs, from 7911816f alone, without 7911816f, without 827992b2 and without both; this analysis was added after the main results were known. The sparsity pair was specified in writing and committed on 23 November 2026, before any model was fitted: each candidate refitted as presence/absence in place of CLR abundance, and as CLR abundance with per-sample Shannon diversity, each with and without log chloroplast fraction and collection date.

### Multiplicity

Benjamini-Hochberg correction was applied within separate families: the 121 per-taxon Cox models in MDA; the 121 per-taxon Wilcoxon tests; the per-taxon Cox models within each preprocessing condition of Fig. 2C; the four candidate coefficients within each chloroplast adjustment form of Fig. 4; the four candidate presence/absence coefficients; and, in the spatial stream, the eligible taxa within each section, with a pooled correction across all 276 section-taxon tests reported beside it. These families were defined after the analyses were run, and the *Saccharopolyspora* specifications span several of them. All other p-values are nominal and unadjusted and are read as descriptive.

### Evidence scoring and the admission gate

Each candidate was scored on seven streams: contamination robustness, spatial co-localization, host-response coupling, functional plausibility, clinical consistency, external validation and label-permutation control. A stream that could not be assessed was recorded as blank, never as zero. Streams carry fixed weights (contamination robustness 0.20; spatial co-localization, host-response coupling, functional plausibility and clinical consistency 0.15 each; external validation and label-permutation control 0.10 each). The partial MCPS is the weighted mean over assessed streams, with weights renormalized to sum to one. Tiers are high (≥ 0.75), moderate (≥ 0.50) and low. The weights and tiers were taken from the project’s planning document, whose first version cannot be dated from the record, so we do not claim that they were fixed before the survival results were seen.

Contamination robustness is the fraction of seven ASV-level filtering setups in which a candidate’s univariate Cox model in MDA has p < 0.05. Clinical consistency and label-permutation control are each computed as max(0, 1 − p/0.05), where p is the larger of the Cox and Wilcoxon FDRs for clinical consistency and the permutation p for label-permutation control (survival shuffled across the 42 patients, 999 permutations). Label-permutation control re-tests the same survival association as clinical consistency and is not a contamination screen. Functional plausibility used PICRUSt2 (36) predictions against a panel of 16 Kyoto Encyclopedia of Genes and Genomes (KEGG) orthologs covering four mechanisms; a candidate scored 0.5 if at least one mechanism was supported and 0 otherwise, the ceiling reflecting that the evidence is predicted rather than measured. A tier computed from a partial score is recorded as tentative and does not by itself admit a candidate; admission also requires that no identified confound is unresolved. Neither the coverage threshold nor the criterion for when a confound counts as resolved was written down before the results, so the admission decision is a proposed judgment rather than a scored rule.

### Spatial transcriptomics

Dataset eligibility criteria (poly-A capture, open raw FASTQs, a spot grid able to meet the off-tissue minimum, per-section coordinates, recorded tissue context) were committed on 28 October, before geometry assessment and processing of the cohort; one section, Pt-1A, had been evaluated as a pilot under an earlier pipeline on 10 October and was reprocessed with the cohort. GSE274557 (23) was the only eligible PDAC dataset.

Barcodes and unique molecular identifiers (UMIs) were extracted with UMI-tools 1.1.6 (37) against the Visium v1 whitelist. Host reads were removed by alignment to GRCh38 with GENCODE v47 using STAR (38), template-switch oligo reads were removed with cutadapt 5.2 (39), and the remaining reads were classified with Kraken2 2.17.2 (40) (Standard database, June 2026 build) and Bracken 3.0.1 (41). Reads were counted at clade level, and only Bacteria and Archaea were eligible.

The off-tissue decay criterion is a one-sided partial Spearman correlation between a taxon’s off-tissue reads and distance from the nearest tissue spot, conditioned on log host reads per spot, with Benjamini-Hochberg q < 0.05 and rho ≤ −c. The p and q values treat off-tissue spots as independent and are likely optimistic, which is one reason the criterion also requires an effect size. The threshold c = 0.2 was set as half the calibration-half partial rho of *Fusobacterium* on a colorectal positive-control section (CRC_16) (24), rounded to the nearest tenth, and was frozen on 9 October 2026, before any pancreatic section was evaluated. Taxa needed at least 50 reads in the section, an on-tissue prevalence of at least 1% and presence in at least one off-tissue spot to be tested; the last condition was added as a correction (Supplementary Table 1).

Section-level exclusions were the off-tissue spot minimum and tissue minimum, fixed before testing; host-alignment QC (more than 15% unmapped reads), applied retrospectively; and barcode failure, recorded when it occurred. For any section meeting the criterion, the driving reads were checked for residual human sequence by bowtie2 alignment to GRCh38 in end-to-end and local modes (42) and compared with a matched null built the same way from sections that did not meet the criterion (Supplementary Fig. 1).

### Software and reproducibility

The 16S analyses were run in R 4.6.1 with the survival, splines, vegan, phyloseq, data.table and here packages. The archived release regenerates the reported values from the deposited tables through a single entry point (run_all.R), which stops with a named error if any value differs from its recorded expected value; independent runs of the archived release from clean copies under R 4.3.3, R 4.4.3 and R 4.5.3 reproduced all 145 recorded values. The high-performance computing steps are documented by their scripts, environment files and database provenance. Figures were drawn in Python 3.11.6 with matplotlib 3.10.6, lifelines 0.30.3 and statsmodels 0.15.0. This is a retrospective secondary analysis of public data, so blinding and randomization do not apply. Reporting follows the Strengthening The Organization and Reporting of Microbiome Studies (STORMS) checklist (43) (Supplementary Table 2).

### Use of generative AI

The study design, analysis plan and its amendments, choice of cohorts and targets, interpretation and conclusions are the authors’. Claude (Anthropic), a large language model, was used as a programming and writing assistant under the authors’ direction: to help write analysis and reporting scripts, which the authors ran and checked against the analysis outputs, and to help edit the text. ChatGPT (OpenAI) was used to paraphrase explanatory annotations in the R notebooks and to correct English grammar; it was not used for analysis. No figure, table, image or data was generated by AI. The authors take full responsibility for the content.

## Data availability

All sequence data analyzed here are public. The 16S rRNA gene reads for the MD Anderson and Johns Hopkins cohorts are from SRA BioProject PRJNA542615 (Riquelme et al., ref. 21). The Visium spatial transcriptomics of primary and metastatic PDAC are from GEO GSE274557 (Pei et al., ref. 23). The colorectal (CRC_16) and oral squamous cell carcinoma (OSCC_2) positive-control Visium sections are from SRA BioProject PRJNA811533 (Galeano Niño et al., ref. 24). Reference resources were SILVA 138.1 (ref. 33), NCBI RefSeq plastid genomes release 238 (ref. 35), the NCBI 16S_ribosomal_RNA and core_nt BLAST databases, GRCh38 with GENCODE v47 annotation, and the Kraken2 Standard database (June 2026 build). Code, frozen procedures, the amendment record, derived tables and the per-spot spatial tables used as Tier 1 inputs are archived at Zenodo (https://doi.org/10.5281/zenodo.24796582). The figure scripts used for the submitted figures and the analyses added after internal review are in version 1.1.0 of that record (https://doi.org/10.5281/zenodo.25100100). The source-data workbooks named in the figure legends and in the supplementary material list (Fig1_source_data.xlsx to Fig6_source_data.xlsx and Supplementary_source_data.xlsx) are in the manuscript/source_data folder of version 1.1.0.

## Acknowledgments

We thank the investigators of the Riquelme et al. study and the depositors of PRJNA542615, and the generators of the spatial transcriptomics data (Pei et al., GSE274557; Galeano Niño et al., PRJNA811533), for making their data publicly available; this work would not have been possible otherwise. This work was completed in part using the Explorer Cluster, supported by Northeastern University’s Research Computing team. This work was supported by University of Arkansas startup funds and the Center for Agricultural Data Analytics (CADA). No external funding supported this work, and no funder had any role in study design, analysis, or the decision to publish.

## Author contributions (CRediT)

Rushikesh R. Lagad and Naisargi Modha contributed equally to: conceptualization, methodology, software, formal analysis, investigation, data curation, validation, visualization, writing (original draft), writing (review and editing). Aranyak Goswami: conceptualization, supervision, resources, funding acquisition, writing (review and editing).

## Ethics statement

This study reanalyzed only publicly available, de-identified data (SRA PRJNA542615 and PRJNA811533; GEO GSE274557) and generated no new human or animal data. It is not human subjects research under University of Arkansas policy, and no IRB approval was sought.

## Competing interests

The authors declare no competing interests.

## Supplementary material

**Supplementary Text. Supplementary Methods and Supplementary Notes S1 to S6.** Full methods, with parameters, provenance and decision records, and the full account of analyses summarized in the main text.

Supplementary Tables 1 to 7 are provided as a separate file. Source data for Supplementary Figs. 1 to 4 are in Supplementary_source_data.xlsx; Supplementary Fig. 5 is regenerated by the release.

**Supplementary Table 1. Amendment and deviation log.** Procedure versions, 20 numbered spatial amendments with dates and commit hashes (amendment 9 has no entry of its own and is reconstructed from references; amendment 16 was recorded late), two corrections made after their results (22 November, the candidate testability count; 27 November, the eligibility rule and pooled test family, 281 to 276 tests), and 16S-stream deviations, each marked by whether the rule preceded the result it governs.

**Supplementary Table 2. STORMS checklist.** All 69 items of STORMS v1.03 with reporting status and location.

**Supplementary Table 3. Chloroplast-assigned ASV validation.** One row per ASV (53): sequence, prevalence, reads, SILVA lineage, best plastid hit (accession, identity, coverage, number of plastid genomes tied at the top identity), best bacterial hit (accession, genus, identity, coverage), identity gap, and verdicts under both rules, with the confound statistics and adjusted candidate models recomputed for the 46-, 45- and strict 43-ASV sets. Database versions and build dates are given with the table; sequences, SILVA lineages and accessions are in the accompanying workbook.

**Supplementary Table 4. Chloroplast fraction definitions.** *Saccharopolyspora* adjusted hazard ratio, chloroplast-only Cox p-value and presence counts with Fisher p for the fraction computed from all 53 ASVs, from 7911816f alone, without 7911816f, without 827992b2 and without both.

**Supplementary Table 5. Sparsity specifications.** Each candidate as CLR abundance and as presence/absence, unadjusted and adjusted for log chloroplast fraction and collection date, with and without Shannon diversity, and proportional-hazards tests for both adjusted specifications; part C lists the nine primary and specified exploratory Cox models with N, events and proportional-hazards tests, and leave-one-out refits of the adjusted Saccharopolyspora models.

**Supplementary Table 6. Audit of the original signature taxa.** All ASVs assigned by exact genus name to *Pseudoxanthomonas*, *Streptomyces*, *Saccharopolyspora* and *Bacillus* with the filter that removed each, the four retained ASVs with unadjusted and adjusted estimates, and the exploratory genus-level models. The single retained Bacillus ASV (38367a8a) is present in 10 of 68 samples; the genus-level Bacillus bin, which pools all eight Bacillus ASVs, is present in 17 of 67. The full ASV list, with sequences and SILVA lineages, and the 78 ASVs from 23 other genera that an earlier substring match had grouped under Bacillus, are in the accompanying workbook.

**Supplementary Table 7. Analyses added after internal review.** (A) Every model fitted for the *Saccharopolyspora* ASV bc0acef0, with estimate, 95% CI and p. (B) Firth-penalized logistic models of long- versus short-term survival for the four candidates, in MD Anderson and in all 66 samples. (C) Chloroplast presence by survival group within collection eras (MD Anderson) and at Johns Hopkins. (D) Sequencing depth by survival group.

**Supplementary Fig. 1. Host-read (E10) checks for the two qualifying sections.** (A) Sensitivity of the two bowtie2 modes to known-human reads (amendment 11 control on unspliced reads; GRCh38 index built from the same FASTA as the STAR index). End-to-end mode (–very-sensitive) detected 78.06% of known-human reads, below the 95% pass mark fixed before the run (amendment 12); local mode detected 100.00%. (B) Percentage of reads driving each decline that align to GRCh38, in end-to-end (open) and local (filled) mode, for the two qualifying sections and for the matched null (amendment 17). The null was built from the strongest-declining taxon in each assessable NOT MET section, with reads recovered exactly as E10 recovers them and a 50-read minimum fixed in advance; 5 of 36 donors cleared the minimum. The dashed line marks the 50% human threshold and the gray band the 35 to 65% range in which BLAST decides (amendment 13). Pt-2B *Clostridium* (387 reads): 0.00% end-to-end, 0.26% local. Pt-5A *Mycobacterium* (461 reads): 0.00% and 1.30%. Both fall inside the null range (0.00 to 28.57%, median 1.59%). (C) Interpretation. An earlier comparison against 3.30% human in 1,000 random unmapped reads was withdrawn as invalid, because Kraken2 clade assignment removes human-like sequence by construction; the matched null replaces it.

**Supplementary Fig. 2. Second positive control, OSCC_2 (PRJNA811533).** Criteria committed (098a8d3, 19 October, 2:22 pm) after download but before barcode extraction or any microbial output. (A) Recovery of the six expected genera. Dark bars: reads assigned exactly at genus rank in the denoised table, the committed method; four of six were recovered (criterion at least four), Tier A(a) PASS. Light bars: clade-level reads from the Kraken2 report, shown for context only. *Finegoldia* and *Helcococcus* are present at clade level (57,848 and 12,534 reads) but have no genus-rank assignments, so the committed method misses them; this finding led to clade counting in pipeline v4. n.r., not reported in the log. (B) Per-spot Spearman correlation of *Fusobacterium* counts between this pipeline and the authors’ OSCC_2 table, over all 4,992 barcodes (criterion at least 0.5; Tier A(b) PASS) and over the two non-zero subsets. Tier B (the off-tissue decay criterion) could not be run because tissue positions were unavailable at processing time, so OSCC_2 is reported as a partial control.

**Supplementary Fig. 3. The log-form result does not depend on the offset.** Chloroplast fraction entered as log10(fraction + offset) for five offsets in the MDA cohort (n = 42, 32 deaths). The offset of 10⁻⁴ was used in the main analysis; 6.5 × 10⁻⁴ is half the smallest non-zero fraction, the form used for the archived AIC comparison. (A) Chloroplast alone: p between 3 × 10⁻⁶ and 6 × 10⁻⁶ at every offset; C-index 0.727 throughout, since the offset does not change patient ranks. (B) Each candidate’s p, adjusted for log chloroplast and collection date. No candidate reaches p < 0.05 at any offset. *Saccharopolyspora* comes closest at the smallest offset (p = 0.052; HR 0.83, 95% CI 0.69 to 1.00), and its p falls steadily as the offset shrinks. These p-values are not corrected for multiplicity. (C) Model fit for chloroplast alone. The half-minimum offset fits best (AIC 168.78); 10⁻⁴ is 1.06 AIC units worse.

**Supplementary Fig. 4. Candidate assessability at Johns Hopkins (JHH).** Detection rates for each candidate ASV in the MDA discovery cohort (open circles, n = 42) and in JHH (filled circles, n = 24). A JHH comparison was assessable only where the ASV was detected in at least 25% of samples (6 of 24), a rule committed on 4 November after the MDA results existed and recorded as post-selection. The threshold sits just below the lowest MDA detection rate at which a candidate was nominated (*Corynebacterium*, 26%). Only *Saccharopolyspora* is assessable (9 of 24): higher in long-term survivors, matching the MDA direction (two-sided Wilcoxon on CLR abundance, p = 0.049, unadjusted, and not adjusted for chloroplast fraction). *Collinsella* (5 of 24), *Corynebacterium* (2 of 24) and *Staphylococcus* (0 of 24) are recorded as not testable rather than as failures.

**Supplementary Fig. 5. Proportional hazards and influence for the four Saccharopolyspora (bc0acef0) specifications.** MDA, n = 42, 32 deaths. One page per model: CLR unadjusted (page 1), CLR adjusted for log chloroplast fraction and collection date (page 2), presence/absence unadjusted (page 3), presence/absence adjusted (page 4). On each page: scaled Schoenfeld residuals for the candidate term against time with a smooth and its band (a flat line means proportional hazards); dfbeta for the candidate term per patient, three largest labeled; fitted survival with its 95% confidence band, computed on the log-log scale; N, events and cox.zph p-values. Patient index 7 (a long-term survivor, censored at 140 months, no reads of the taxon) has the largest influence in all four models. Leave-one-out refits of the adjusted CLR model give p from 0.023 to 0.156, with 39 of 42 above 0.05 (0.023 without patient 7, term PH p = 0.146); every leave-one-out refit of the adjusted presence/absence model stays below 0.05 (0.002 to 0.040). Among the other candidates’ adjusted models in Supplementary Table 5, the Collinsella presence/absence model has term p = 0.046 (global 0.082) and the rest have term p of 0.09 or more, which does not establish that proportional hazards hold. The Schoenfeld panels plot time on the Kaplan-Meier scale, so tick spacing is not linear in months. Source: scripts/reviewer_stats.R; model inventory and leave-one-out table in Supplementary Table 5.

## References

1. National Cancer Institute, Surveillance, Epidemiology, and End Results Program. 2026. Cancer stat facts: pancreatic cancer. https://seer.cancer.gov/statfacts/html/pancreas.html. Accessed 9 December 2026.

2. Sung H, et al. 2026. Global cancer statistics 2024: GLOBOCAN estimates of incidence and mortality worldwide for 34 cancers in 186 countries. CA Cancer J Clin 76:e70090. doi:10.3322/caac.70090

3. Poore GD, et al. 2020. Microbiome analyses of blood and tissues suggest cancer diagnostic approach. Nature 579:567–574. doi:10.1038/s41586-020-2095-1. Retracted 2024; see ref. 4.

4. Poore GD, et al. 2024. Retraction Note: Microbiome analyses of blood and tissues suggest cancer diagnostic approach. Nature 631:694. doi:10.1038/s41586-024-07656-x

5. Gihawi A, et al. 2023. Major data analysis errors invalidate cancer microbiome findings. mBio 14:e01607–23. doi:10.1128/mbio.01607-23

6. Salter SJ, et al. 2014. Reagent and laboratory contamination can critically impact sequence-based microbiome analyses. BMC Biol 12:87. doi:10.1186/s12915-014-0087-z

7. Eisenhofer R, et al. 2019. Contamination in low microbial biomass microbiome studies: issues and recommendations. Trends Microbiol 27:105–117. doi:10.1016/j.tim.2018.11.003

8. Fierer N, et al. 2025. Guidelines for preventing and reporting contamination in low-biomass microbiome studies. Nat Microbiol 10:1570–1580. doi:10.1038/s41564-025-02035-2

9. Austin GI, Korem T. 2025. Compositional transformations can reasonably introduce phenotype-associated values into sparse features. mSystems 10:e00021–25. doi:10.1128/msystems.00021-25

10. Salzberg SL. 2025. Reply to Austin and Korem, “Compositional transformations can reasonably introduce phenotype-associated values into sparse features”. mSystems 10:e00248–25. doi:10.1128/msystems.00248-25

11. Li Y, et al. 2025. The new microbiome on the block: challenges and opportunities of using human tumor sequencing data to study microbes. Nat Methods 22:1788–1799. doi:10.1038/s41592-025-02807-y

12. Salzberg SL, Chia M, Tay A, de Miranda NFCC, Smit V, Wesseling J, Irizarry R, Marshall B, Willerslev E, Neefjes J, Nagarajan N. 2026. Setting higher standards for reports of microbial species in human cancers. Nat Cancer 7:414–423. doi:10.1038/s43018-026-01121-6

13. Zhu L, et al. 2026. Rethinking the tumor microbiome: methodological challenges and a framework for rigorous research. mLife 5:531–540. doi:10.1002/mlf2.70107

14. Pushalkar S, et al. 2018. The pancreatic cancer microbiome promotes oncogenesis by induction of innate and adaptive immune suppression. Cancer Discov 8:403–416. doi:10.1158/2159-8290.CD-17-1134. Correction, Cancer Discov 10:1988, doi:10.1158/2159-8290.CD-20-1573

15. Nejman D, et al. 2020. The human tumor microbiome is composed of tumor type-specific intracellular bacteria. Science 368:973–980. doi:10.1126/science.aay9189

16. Fletcher AA, Kelly MS, Eckhoff AM, Allen PJ. 2023. Revisiting the intrinsic mycobiome in pancreatic cancer. Nature 620:E1–E6. doi:10.1038/s41586-023-06292-1

17. May MS, Park H, Moallem DH, Seeram D, Dajiang S, Hibshoosh H, Jamison JK, Uhlemann A-C, Manji GA. 2025. Low bacterial biomass in human pancreatic cancer and adjacent normal tissue. Int J Mol Sci 26:140. doi:10.3390/ijms26010140

18. Abe S, Masuda A, Matsumoto T, et al. 2024. Impact of intratumoral microbiome on tumor immunity and prognosis in human pancreatic ductal adenocarcinoma. J Gastroenterol 59:250–262. doi:10.1007/s00535-023-02069-5

19. Ghaddar B, Biswas A, Harris C, Omary MB, Carpizo DR, Blaser MJ, De S. 2022. Tumor microbiome links cellular programs and immunity in pancreatic cancer. Cancer Cell 40:1240–1253.e5. doi:10.1016/j.ccell.2022.09.009

20. Dang L, et al. 2026. Profiling the intratumoral microbiome in murine pancreatic ductal adenocarcinoma: a longitudinal assessment of contamination sources and decontamination strategies. mSystems e01098–26. doi:10.1128/msystems.01098-26

21. Riquelme E, et al. 2019. Tumor microbiome diversity and composition influence pancreatic cancer outcomes. Cell 178:795–806.e12. doi:10.1016/j.cell.2019.07.008

22. Lacey J. 1997. Actinomycetes in composts. Ann Agric Environ Med 4:113–121.

23. Pei G, Min J, Rajapakshe KI, et al. 2025. Spatial mapping of transcriptomic plasticity in metastatic pancreatic cancer. Nature 642:212–221. doi:10.1038/s41586-025-08927-x

24. Galeano Niño JL, et al. 2022. Effect of the intratumoral microbiota on spatial and cellular heterogeneity in cancer. Nature 611:810–817. doi:10.1038/s41586-022-05435-0

25. Saarenpää S, et al. 2024. Spatial metatranscriptomics resolves host–bacteria–fungi interactomes. Nat Biotechnol 42:1384–1393. doi:10.1038/s41587-023-01979-2

26. Duan T, Rosenbaum A, Chandra V, Tiraboschi L, Rescigno M, McAllister F, Straussman R, Meisel M. 2026. Toward a consensus on the tumor microbiota: evidence, standards, and interpretation. Cancer Cell 44:696–702. doi:10.1016/j.ccell.2026.02.011

27. Lusk RW. 2014. Diverse and widespread contamination evident in the unmapped depths of high throughput sequencing data. PLoS One 9:e110808. doi:10.1371/journal.pone.0110808

28. Ghaddar B, Blaser MJ, De S. 2026. Reliable detection of Host-Microbe Signatures in cancer using PRISM. Cancer Cell 44:879–890.e3. doi:10.1016/j.ccell.2026.01.007

29. de Goffau MC, et al. 2019. Human placenta has no microbiome but can contain potential pathogens. Nature 572:329–334. doi:10.1038/s41586-019-1451-5

30. Davis NM, et al. 2018. Simple statistical identification and removal of contaminant sequences in marker-gene and metagenomics data. Microbiome 6:226. doi:10.1186/s40168-018-0605-2

31. Bolyen E, et al. 2019. Reproducible, interactive, scalable and extensible microbiome data science using QIIME 2. Nat Biotechnol 37:852–857. doi:10.1038/s41587-019-0209-9

32. Callahan BJ, et al. 2016. DADA2: high-resolution sample inference from Illumina amplicon data. Nat Methods 13:581–583. doi:10.1038/nmeth.3869

33. Quast C, et al. 2013. The SILVA ribosomal RNA gene database project: improved data processing and web-based tools. Nucleic Acids Res 41:D590–D596. doi:10.1093/nar/gks1219

34. Camacho C, et al. 2009. BLAST+: architecture and applications. BMC Bioinformatics 10:421. doi:10.1186/1471-2105-10-421

35. Goldfarb T, et al. 2025. NCBI RefSeq: reference sequence standards through 25 years of curation and annotation. Nucleic Acids Res 53:D243–D257. doi:10.1093/nar/gkae1038

36. Douglas GM, et al. 2020. PICRUSt2 for prediction of metagenome functions. Nat Biotechnol 38:685–688. doi:10.1038/s41587-020-0548-6

37. Smith T, Heger A, Sudbery I. 2017. UMI-tools: modeling sequencing errors in Unique Molecular Identifiers to improve quantification accuracy. Genome Res 27:491–499. doi:10.1101/gr.209601.116

38. Dobin A, et al. 2013. STAR: ultrafast universal RNA-seq aligner. Bioinformatics 29:15– 21. doi:10.1093/bioinformatics/bts635

39. Martin M. 2011. Cutadapt removes adapter sequences from high-throughput sequencing reads. EMBnet J 17:10–12. doi:10.14806/ej.17.1.200

40. Wood DE, Lu J, Langmead B. 2019. Improved metagenomic analysis with Kraken 2. Genome Biol 20:257. doi:10.1186/s13059-019-1891-0

41. Lu J, et al. 2017. Bracken: estimating species abundance in metagenomics data. PeerJ Comput Sci 3:e104. doi:10.7717/peerj-cs.104

42. Langmead B, Salzberg SL. 2012. Fast gapped-read alignment with Bowtie 2. Nat Methods 9:357–359. doi:10.1038/nmeth.1923

43. Mirzayi C, et al. 2021. Reporting guidelines for human microbiome research: the STORMS checklist. Nat Med 27:1885–1892. doi:10.1038/s41591-021-01552-x

